# Physicochemical Characterization and In Vitro Biological Evaluation of Copper- and Zinc-Associated 6-Gingerol Self-Emulsifying Formulations

**DOI:** 10.64898/2026.11.30.770319

**Authors:** Douae Nihed Habiballah, Lai Jiang, Fanzhu Li

**Author notes:** Correspondence: Fanzhu Li.

## Abstract

6-Gingerol is a bioactive compound with anti-inflammatory and immunomodulatory properties, although its pharmaceutical application is limited by poor aqueous solubility. This study investigated the physicochemical characteristics and in vitro neutrophil responses of self-emulsifying drug delivery systems (SEDDS) containing 6-gingerol and its copper- and zinc-associated forms. Metal-associated preparations were characterized using UV-visible spectroscopy, Fourier-transform infrared spectroscopy (FTIR), and molecular dynamics (MD) simulations, while the resulting SEDDS formulations were evaluated by dynamic light scattering (DLS) and transmission electron microscopy (TEM). Their biological effects were investigated in mouse bone marrow-derived neutrophils by MTT assays, immunofluorescence microscopy and measurement of myeloperoxidase (MPO) activity. Spectroscopic analyses revealed changes in the electronic and vibrational properties of 6-gingerol upon interaction with metal ions, and MD simulations showed differences in the molecular aggregation behavior. The mean droplet sizes of 6-gingerol, 6-gingerol-Zn and 6-gingerol-Cu SEDDS were 23.15 ± 1.73, 180.93 ± 18.21 and 481.23 ± 32.16 nm, respectively. Compared with the PMA-activated control, MPO activity in PMA-activated neutrophils was inhibited by about 37.4%, 40.7%, and 53.9% in 6-gingerol-, 6-gingerol-Zn-, and 6-gingerol-Cu-treated neutrophils, respectively. Immunofluorescence microscopy demonstrated corresponding qualitative differences in NET-associated extracellular DNA and MPO staining patterns. Overall, the results showed that the different formulations had different physicochemical properties and MPO-related cellular responses and can be used as a basis for future studies on metal-based 6-gingerol delivery systems.

## 1. Introduction

Neutrophil extracellular traps (NETs) are extracellular frameworks released by neutrophils in response to pathogen or inflammatory stimulation. They consist chiefly of DNA, histones and granule proteins such as myeloperoxidase (MPO) and are important for host defense [1]. Abnormal NET formation or impaired NET clearance, however, has been tightly linked to the onset and progression of a range of inflammatory and autoimmune diseases such as systemic lupus erythematosus (SLE) and rheumatoid arthritis [1]. Therefore, the regulation of neutrophil activation and NET formation has become an important direction for the study of inflammation [1]. 6-Gingerol is one of the major active constituents of ginger (*Zingiber officinale*) and possesses biological activities such as anti-inflammatory and antioxidant effects [2,3]. Moreover, a previous study demonstrated that 6-gingerol can modulate neutrophil activation and reduce NET formation in lupus-related experimental models [3], which provides a basis for its application in NET-related inflammation research.

6-gingerol possesses diverse biological activities; nevertheless, its low water solubility and rapid in vivo metabolism must be considered in pharmaceutical development [4,5]. In addition to the improvement of its formulation performance by pharmaceutical delivery systems, the interaction between metal ions and bioactive molecules is also a strategy to change their physicochemical properties and biological performance. 6-Gingerol contains oxygen-containing functional groups such as hydroxyl and carbonyl groups which may provide potential interactive sites for metal ions. The formation of associated systems between gingerol and metal ions and their biological properties were reported in the previous studies [6,7]. Copper and zinc are important trace elements involved in various physiological processes and are closely related to redox regulation and immune cell function [8–10]. However, whether the systems formed after the binding of copper and zinc ions to 6-gingerol exhibit different physicochemical characteristics and neutrophil responses still requires further investigation.

Self-emulsifying drug delivery systems (SEDDS) are generally composed of an oil phase, surfactants, and co-surfactants, and can form fine droplets upon appropriate dispersion in aqueous media, providing a route for the formulation development of hydrophobic active ingredients. Previous studies have used SEDDS and other lipid-based delivery systems to improve the formulation performance of 6-gingerol and have reported their potential for dissolution or in vivo absorption [11–14]. However, after 6-gingerol is combined with different metal ions, its dispersion characteristics in SEDDS and the corresponding in vitro biological performance have not been sufficiently compared. Combining metal association with SEDDS formulation is helpful for comparing the characteristics of different 6-gingerol preparations from the perspectives of physicochemical properties and cellular responses.

Based on the above background, this study prepared SEDDS formulations containing 6-gingerol and its copper- and zinc-associated forms and compared their physicochemical properties and in vitro biological performance. First, UV-visible spectroscopy, Fourier-transform infrared spectroscopy, and molecular dynamics simulations were used to analyze the interactions between 6-gingerol and metal ions and the molecular aggregation behavior. Subsequently, dynamic light scattering and transmission electron microscopy were used to characterize the particle size, dispersion characteristics, and morphology of the different SEDDS formulations. Finally, we used a mouse bone marrow-derived neutrophil in vitro model stimulated with phorbol 12-myristate 13-acetate (PMA) and MTT assay, immunofluorescence observation and MPO activity measurement were performed to evaluate the effects of the different formulations on cellular metabolic activity, NET-associated morphological characteristics and MPO activity. The objective of this study was to compare the physicochemical characteristics of metal-associated 6-gingerol SEDDS and the differences in their in vitro neutrophil responses, providing experimental evidence for further research on related formulations.

## 2. Methods

### 2.1 Mouse Models

Male C57BL/6JNifdc mice (Jackson Laboratory substrain; National Institutes for Food and Drug Control), aged 6-8 weeks, were obtained from Beijing Weitong Lihua Laboratory Animal Technology Co., Ltd. (China; production licence No. SCXK (Zhe) 2024-0001). All experiments were performed under protocols approved by the Animal Care and Use Committee of Zhejiang Chinese Medical University (No. IACUC-20240311-08). Animals were humanely euthanized before isolation of the femur and tibia for marrow extraction. All possible measures were taken to minimize animal suffering in accordance with the national guidelines for laboratory animal care in China. Mice were maintained under a 12 h light/dark cycle, at 22 ± 2 ℃ and 50% ± 10% humidity, with unrestricted access to food and water.

### 2.2 Materials and Reagents

6-Gingerol (≥98% purity; CAS No. 23513-14-6; Lot No. C16387485), ethyl oleate (≥75.0%, GC; CAS No. 111-62-6; Lot No. C10044803), Cremophor EL (CAS No. 61791-12-6; Lot No. C10072355), 1,2-propanediol (≥99%; CAS No. 57-55-6; Lot No. C15143662; Product Code P815581-5000 mL), ethanol (96%, analytical reagent grade), and phorbol 12-myristate 13-acetate (PMA; ≥98% purity; CAS No. 16561-29-8; Lot No. C17320452) were purchased from Macklin Biochemical Co., Ltd. (Shanghai, China). Copper (II) nitrate trihydrate [Cu(NO3)2·3H2O; 99% purity; CAS No. 10031-43-3; Lot No. G2303432], zinc chloride (ZnCl2; 99.95% purity; CAS No. 7646-85-7; Lot No. H2301184), and potassium bromide (KBr; Cat. No. P116273-100 g; CAS No. 7758-02-3) were obtained from Aladdin Industrial Corporation (Shanghai, China). RPMI 1640 culture medium (1×, with L-glutamine; Cat. No. C11875500BT) was obtained from Gibco (Thermo Fisher Scientific, Suzhou, China), and phosphate-buffered saline (PBS; 1×, without calcium and magnesium; Cat. No. BL302A; Lot No. 26525968AG) was sourced from BioSharp® (Beijing, China). The following reagents and assay kits were provided by Solarbio Life Sciences (Beijing, China): bovine serum albumin (BSA; CAS No. 9048-46-8), Triton X-100 (Cat. No. T8200; CAS No. 9002-93-1), 4′,6-diamidino-2-phenylindole (DAPI; Cat. No. C02-04002; CAS No. 28718-90-3), the MTT Cell Proliferation and Cytotoxicity Assay Kit (Cat. No. M1020), the Mouse Bone Marrow Neutrophil Isolation Kit (Cat. No. P8550; Lot No. 2500070005), and the MPO Activity Assay Kit (Cat. No. BC5710; Lot No. 2509000003).

### 2.3 Synthesis of Gingerol-Metal Complexes

A 1:1 molar ratio of 6-gingerol to zinc chloride (ZnCl2) or copper nitrate [Cu(NO3)2·3H2O] was selected for complex formation. This ratio was based on the coordination potential of 6-gingerol, which has two main donor sites: a phenolic hydroxyl group and a carbonyl group. Both groups are capable of donating electrons and of chelating to a single Zn^2+^ or Cu^2+^ ion in a bidentate manner. The 1:1 molar ratio is a compromise between complex stability and bioavailability. An excess of ligand, i.e. a 1:2 metal:ligand molar ratio, can over-stabilize the complex and prevent the release of active zinc or copper and 6-gingerol at the target site. The 1:1 ratio was selected to form biologically active complexes due to the anti-inflammatory activities of 6-gingerol and zinc or copper ions. This is in line with previous studies showing that moderately stable metal-polyphenol complexes usually have higher biological activity than too stable complexes.

The 6-gingerol-metal complexes were synthesized by mixing 6-gingerol with Cu(NO3)2·3H2O or ZnCl2 in a 1:1 ratio in 2 mL of 96% ethanol. The solution was transferred to a water bath at 60 ℃ for 6 h. A noticeable color change from blue to brown in the copper case and from transparent to light yellow in the zinc case during this process confirmed the formation of the 6-gingerol-metal complexes.

### 2.4 Characterization of 6-Gingerol-Metal Complexes

The formation of metal complexes with 6-gingerol was confirmed by UV-visible spectrophotometry. Spectral measurements were carried out using a Shimadzu UV-3600 spectrophotometer (Shimadzu Corporation, Japan). Absorption spectra of 6-gingerol and its metal complexes were recorded in the 215-800 nm region.

FTIR spectra were measured using a Fourier-transform infrared spectrometer (Nicolet IS50; Thermo Fisher Scientific, USA) with the KBr pellet method. Samples were prepared by grinding approximately 1-2 mg of sample with 100-200 mg of spectroscopic-grade KBr (sample:KBr = 1:50 to 1:100, w/w). The mixture was ground in an agate mortar to form a fine, homogeneous, transparent pellet. Spectra were acquired in the range 4000-400 cm^-1^ with a resolution of 4 cm^-1^ and 32 co-added scans.

### 2.5 Molecular Dynamics Simulation Analysis

Molecular dynamics (MD) simulations were performed using GROMACS 2025.4 to investigate potential intermolecular interactions between 6-gingerol and Cu^2+^ or Zn^2+^ ions. Each simulated system contained 10 molecules of 6-gingerol and 5 metal ions. The AMBER99SB-ILDN force field was used to set up the simulation system, and parameters for 6-gingerol were obtained using the General AMBER Force Field with Austin Model 1-Bond Charge Correction partial charges. The resulting trajectories were analyzed for root-mean-square deviation (RMSD), radius of gyration (Rg), solvent-accessible surface area (SASA), hydrogen bonding, and interaction energy to evaluate structural dynamics and probable intermolecular interactions in the simulated systems.

### 2.6 Composition and Preparation of 6-Gingerol-Metal SEDDS

The 6-gingerol-metal complex (100 mg) was dissolved in ethyl oleate (98.7 mg), Cremophor EL35 (548 mg), and 1,2-propanediol (818.1 mg). The mixture was stirred with a magnetic stirrer until a stable and uniform system was obtained. The prepared 6-gingerol-metal emulsion was diluted with double-distilled water using a magnetic stirrer. The resulting solution was stored at 4 ℃ for future use.

### 2.7 Characterization of 6-Gingerol-Metal SEDDS

The droplet size distribution and zeta potential of the 6-gingerol-SEDDS formulations were measured using a Malvern Zetasizer Nano ZS (Malvern Instruments Ltd., UK). A predetermined amount of 6-gingerol-SEDDS (equivalent to 0.0909 mg of 6-gingerol per 1 mg of SEDDS) was stirred gently with a magnetic stirrer until complete emulsification. The resulting emulsion (2.5 mg/mL, 1 mL) was diluted with double-distilled water (1 mL) before analysis. For droplet size and zeta potential determination, samples were further diluted 1:100 in deionized water to avoid multiple scattering effects. Measurements were conducted at 25 ℃ in a clear disposable zeta cell, and each sample was analyzed in triplicate. Data are expressed as mean ± SD.

The morphology of the 6-gingerol-SEDDS nanoemulsion was examined using a Hitachi H-7650 transmission electron microscope (Hitachi Corporation, Japan). An aliquot of the nanoemulsion (10 µL) was diluted with double-distilled water (90 µL) to reduce sample concentration and avoid droplet clustering. Of the diluted sample, 5-10 µL was applied to a carbon-coated copper grid (200 mesh) and left for 1 min. Excess liquid was removed with filter paper, and the grid was stained with 1% (w/v) phosphotungstic acid (PTA, pH ≈ 7.0) for 30 s. The grid was finally blotted and air-dried. Images were taken at an accelerating voltage of 80-120 kV, and representative micrographs were captured at different magnifications. Particle morphology and size were analyzed using ImageJ software, and particle diameters are presented as histograms.

### 2.8 In Vitro Biological Evaluation

Cell viability in response to 6-gingerol, 6-gingerol-metal complexes, and metal controls was assayed using the MTT assay kit. Bone marrow neutrophils were isolated from C57BL/6JNifdc mice according to the protocol of the bone marrow neutrophil isolation kit. After isolation, cells were suspended in RPMI medium and plated at a density of 1 × 10^5^ cells/well in 96-well plates. Cells were incubated for 30 min before treatment in a humidified 5% CO2 incubator at 37 ℃. The treatment regimens tested were 6-gingerol SEDDS, 6-gingerol-Cu SEDDS, and 6-gingerol-Zn SEDDS at the same 6-gingerol concentration of approximately 12, 24, and 60 µM, respectively; Cu(NO3)2·3H2O at 2, 3, and 8 µM; ZnCl2 at 3, 6, and 15 µM; and SEDDS vehicle controls at 0.005%, 0.05%, and 0.2% (v/v). Cells were treated for 3 h at 37 ℃. Then, 10 µL of MTT reagent was added to each well and incubated for 2 h at 37 ℃. The supernatant was carefully removed by manual aspiration from the side of each well to avoid disturbing the formazan crystals. The crystals were dissolved in 110 µL of the kit-provided solubilization solution per well. After gentle shaking for 10 min at room temperature, absorbance was measured at 490 nm using a Synergy H1 microplate reader (BioTek Instruments, Winooski, VT, USA). All treatments and vehicle controls were tested in technical duplicates, and experiments were repeated using three independent biological replicates. Data are presented as mean ± SD.

Neutrophils were stimulated with PMA at a final concentration of 100 nM and treated with 6-gingerol, 6-gingerol-Cu, or 6-gingerol-Zn SEDDS formulations at a final concentration of approximately 60 µM. After incubation for 3 h at 37 ℃ in a humidified incubator containing 5% CO2, cells were fixed and stained. Culture media were removed, and cells were washed twice with PBS. Cells were fixed with 4% paraformaldehyde solution for 15 min, permeabilized with 0.1% Triton X-100 in an ice bath for 15 min, and blocked in 1% BSA/PBS for 1 h. Samples were stained overnight at 4 ℃ with Coralite-488-labeled MPO antibodies in 1% BSA/PBS. After three gentle washes with PBS, samples were incubated with DAPI for 5-10 min and washed twice. Samples were maintained in PBS or mounted with antifade medium before imaging. Imaging was performed using a Zeiss LSM 880 confocal laser scanning microscope (Carl Zeiss, Germany).

Culture supernatants were collected after 3 h of stimulation, aliquoted, and stored on ice. MPO activity was determined using a colorimetric MPO assay kit according to the manufacturer’s instructions. MPO activity was calculated according to the kit’s prescribed calculation method. Measurements were performed in technical duplicates and repeated in three independent biological experiments. Data are presented as mean ± SD. Vehicle and reagent blanks were included to account for background absorbance.

## 3. Results

### 3.1. Spectroscopic Characterization of Metal-Associated 6-Gingerol Systems

UV-visible and FTIR spectroscopy were used to investigate the interactions of 6-gingerol with Cu^2+^ and Zn^2+^. Figure 1 shows the UV-visible spectra of free 6-gingerol, the corresponding metal salts, and the prepared metal-associated samples. The free 6-gingerol showed a characteristic absorption band at about 295 nm while the metal salts had low absorbance in this wavelength region. After the interaction with Cu^2+^, the absorption intensity of 6-gingerol increased greatly, and the band was broadened with a red shift (Figure 1A). Conversely, the zinc-associated sample exhibited a small red shift and a moderate increase in absorbance (Figure 1B). These spectral variations reflect that the addition of metal ions changed the electronic environment of 6-gingerol and the changes were more pronounced in copper containing system.

**Figure 1.**
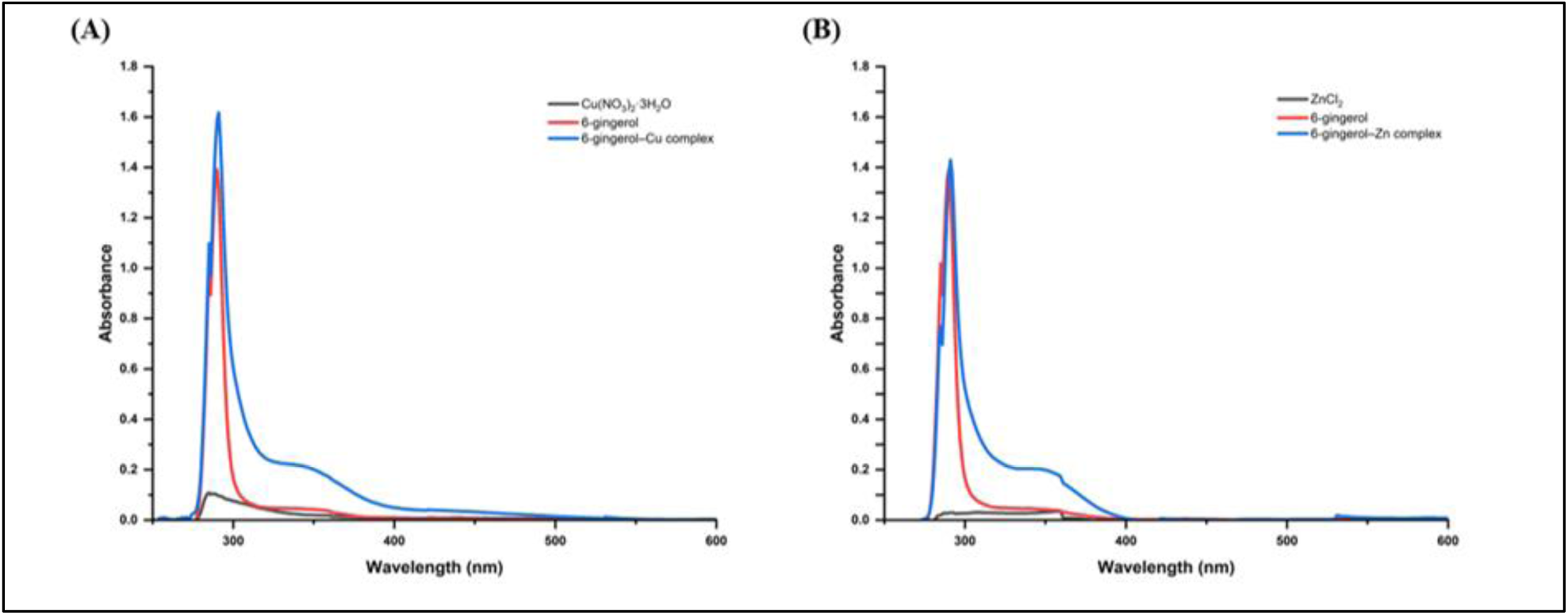
UV-visible absorption spectra of 6-gingerol and its metal-associated preparations. **(A)** Spectra of 6-gingerol, Cu(NO3)2·3H2O, and the Cu-associated preparation. **(B)** Spectra of 6-gingerol, ZnCl2, and the Zn-associated preparation.

FTIR spectroscopy was further used to examine changes in the vibrational characteristics of 6-gingerol after interaction with the metal ions (Figure 2). In the copper-associated system, the O-H stretching band shifted from 3448.15 cm^-1^ in free 6-gingerol to 3422.12 cm^-1^, a red shift of 26.03 cm^-1^ (Figure 2A). The weak absorption band at 3166.59 cm^-1^ in free 6-gingerol was no longer evident in the copper-containing sample. The main C=O stretching band shifted only slightly from 1707.68 to 1706.72 cm^-1^, but an additional shoulder appeared near 1670.08 cm^-1^. The main C-O stretching band shifted slightly from 1236.17 to 1237.13 cm^-1^, with a shoulder appearing at 1209.17 cm^-1^. In addition, the absorption band originally at 563.12 cm^-1^ in the lower-wavenumber region shifted to 559.26 cm^-1^. These changes reflect alterations in the local vibrational environment of the oxygen-containing functional groups of 6-gingerol in the presence of Cu^2+^.

**Figure 2.**
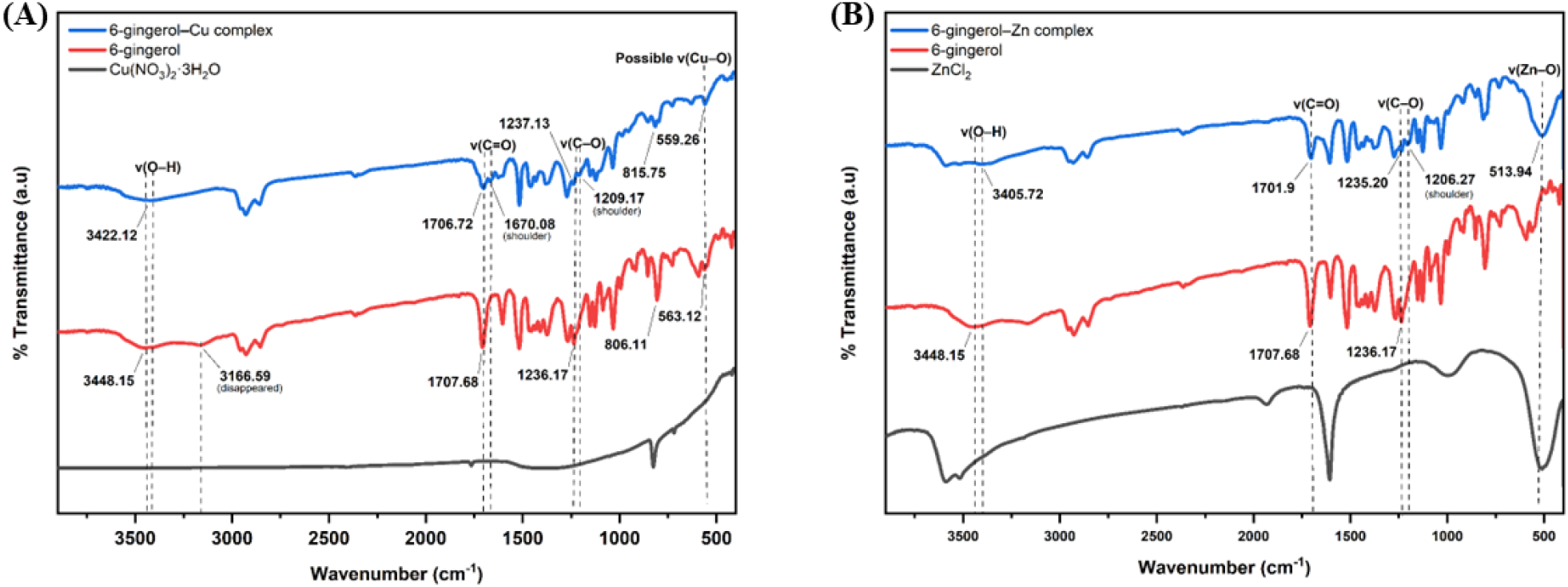
FTIR spectra of 6-gingerol and its metal-associated preparations. **(A)** Spectra of 6-gingerol, Cu(NO_3_)_2_·3H_2_O, and the Cu-associated preparation. **(B)** Spectra of 6-gingerol, ZnCl_2_, and the Zn-associated preparation.

In the zinc-associated system, the O-H stretching band shifted from 3448.16 to 3405.73 cm^-1^, a red shift of 42.43 cm^-1^ (Figure 2B). The C=O stretching band shifted from 1707.69 to 1701.90 cm^-1^, whereas the main C-O stretching band shifted only slightly from 1236.17 to 1235.20 cm^-1^, with an additional shoulder at 1206.28 cm^-1^. Interestingly, a new absorption band located around 513.94 cm^-1^ appeared in the zinc associated sample, whereas it was not found in free 6 gingerol. This wavenumber region is generally attributed to metal-oxygen vibrations, suggesting that zinc ions may interact with the oxygen-containing functional groups of 6-gingerol.

Overall, the UV-visible and FTIR results show that after interaction with Cu^2+^ and Zn^2+^, the absorption characteristics of 6-gingerol and the vibrational environments of some functional groups changed to different extents. These spectral changes are consistent with interactions between the metal ions and 6-gingerol.

### 3.2. Molecular Dynamics Analysis of 6-Gingerol-Metal Interactions

MD simulations were used to investigate the molecular aggregation behavior and intermolecular interactions of 6-gingerol in the presence of Cu^2+^ and Zn^2+^. Figure 3 shows representative structural snapshots at different simulation times. Initially, 6-gingerol molecules and metal ions were randomly distributed in the simulation box. During the course of the simulations, the molecules in both systems began to associate and form aggregated structures. The structural snapshots indicated different aggregation patterns for the copper and zinc containing systems, reflecting the differences in the spatial organization behavior of 6-gingerol molecules in the presence of different metal ions.

**Figure 3.**
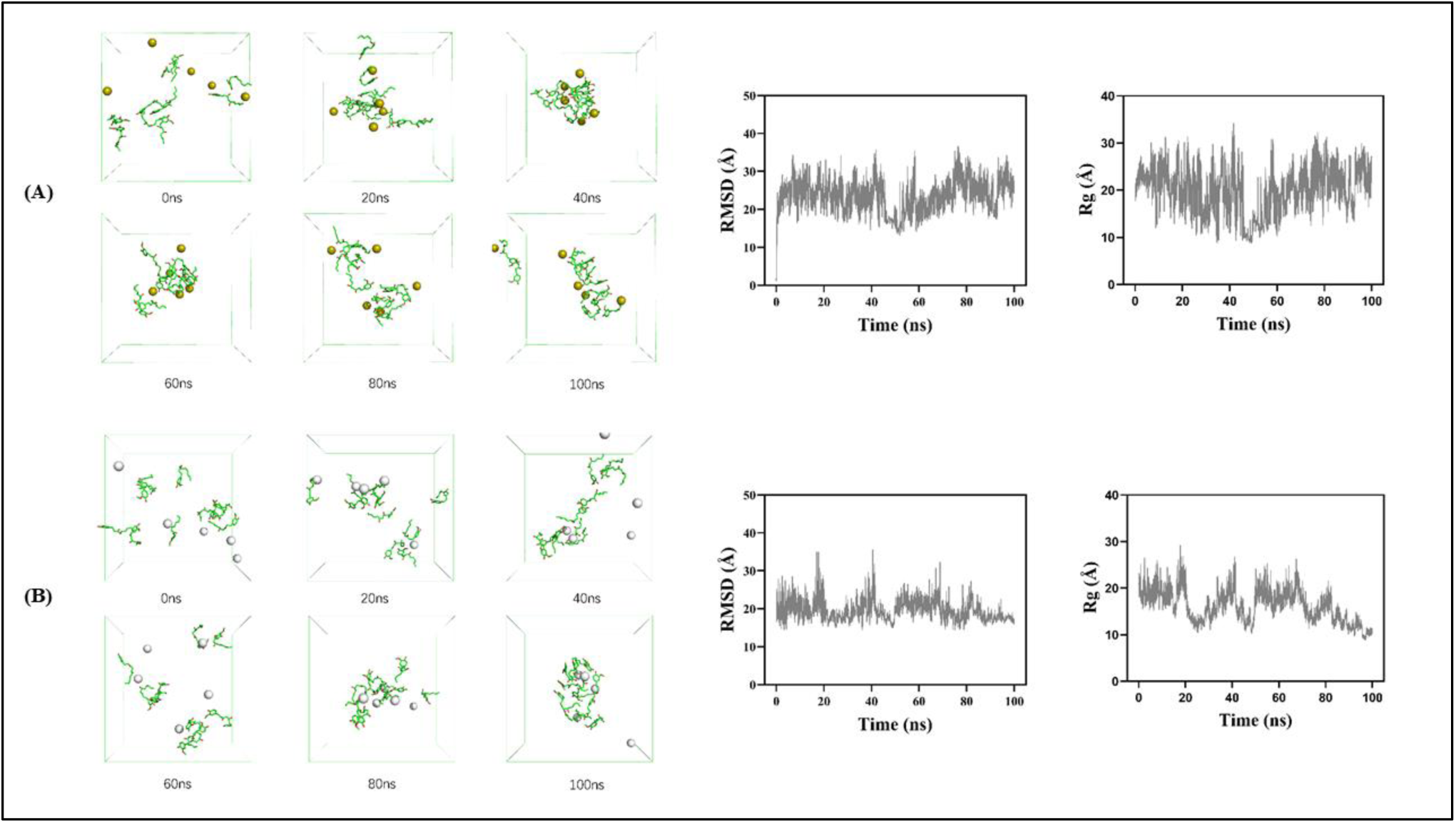
Molecular dynamics simulation snapshots and structural parameters of 6-gingerol-metal systems. Representative MD simulation snapshots showing the spatial organization of 6-gingerol molecules in the presence of metal ions at selected time points between 0 and 100 ns. **(A)** 6-Gingerol-Cu system. **(B)** 6-Gingerol-Zn system. The corresponding RMSD and Rg profiles are shown for each system.

In order to further investigate the dynamic evolution of the aggregated structures, the RMSD and Rg were analyzed (Figure 3). The RMSD of both systems underwent a significant change in the early stage of the simulations, particularly in the first 20 ns, indicating structural rearrangements upon molecular association. After that, the RMSD fluctuated in a relatively small range, suggesting that the global structural changes were reduced compared with the initial stage. Meanwhile, the Rg of both systems showed a general downward trend, suggesting a reduction in the spatial scale of the molecular aggregates. In the later stage of the simulations, the Rg of the 6-gingerol-Cu system was around 20 Å whereas that of the 6-gingerol-Zn system was around 10 Å which showed a lower radius of gyration for the zinc-containing system.

The intermolecular interactions in the simulated systems were characterized by further analyzing the SASA, number of hydrogen bonds, and interaction energies (Figure 4). Both systems exhibited an overall decreasing trend for SASA, which suggests that the solvent-exposed molecular surface area decreased as the molecules aggregated. Hydrogen-bond analysis showed that intermolecular hydrogen bonds formed during the simulations, and their number fluctuated with simulation time, suggesting that hydrogen-bonding interactions may participate in organizing the aggregated structures.

**Figure 4.**
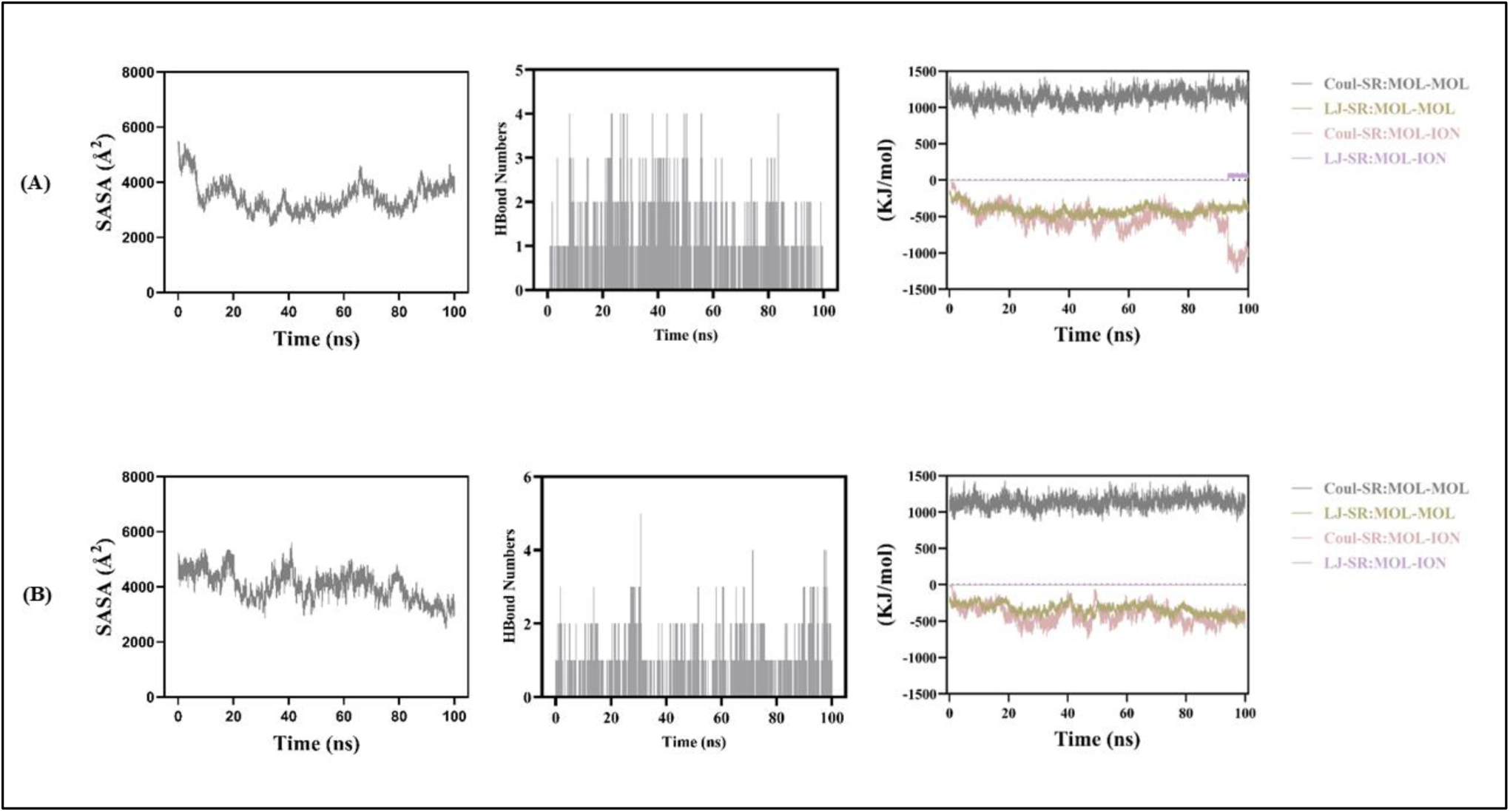
Surface characteristics and intermolecular interaction analysis of 6-gingerol-metal systems during molecular dynamics simulations. Molecular dynamics analysis of the **(A)** 6-gingerol-Cu and **(B)** 6-gingerol-Zn systems. From left to right, the panels show solvent-accessible surface area (SASA), intermolecular hydrogen-bond counts, and calculated short-range interaction energies over the simulation period. Interaction energies include Coulomb-SR and LJ-SR contributions, providing information on electrostatic and van der Waals interactions within the simulated systems.

Interaction energy analysis showed that the short-range Coulomb interaction energies (Coulomb-SR) of both metal systems were negative, and their absolute values were greater than the corresponding Lennard-Jones interaction energies (LJ-SR) (Figure 4). This result indicates that, in the simulation models used, electrostatic interactions made an important contribution to the association of metal ions with 6-gingerol molecules. The MD simulations, along with the Rg, SASA, and hydrogen-bond analysis results, showed the aggregation of 6-gingerol molecules over time in the presence of copper and zinc ions and differences in the molecular organization behavior between the two systems.

### 3.3. Physicochemical Characterization of SEDDS Formulations

TEM and DLS were used to evaluate the physicochemical characteristics of SEDDS containing 6-gingerol and its copper- and zinc-associated forms. TEM images showed that all three formulations formed predominantly spherical or near-spherical dispersed structures, but with clear differences in particle size (Figure 5). The 6-gingerol SEDDS particles were relatively small, mainly distributed in the 40-60 nm range (Figure 5A). In comparison, the 6-gingerol-Zn SEDDS particles were mainly distributed in the 120-180 nm range (Figure 5B), whereas the 6-gingerol-Cu SEDDS had the largest particles, mainly distributed in the 350-500 nm range (Figure 5C).

**Figure 5.**
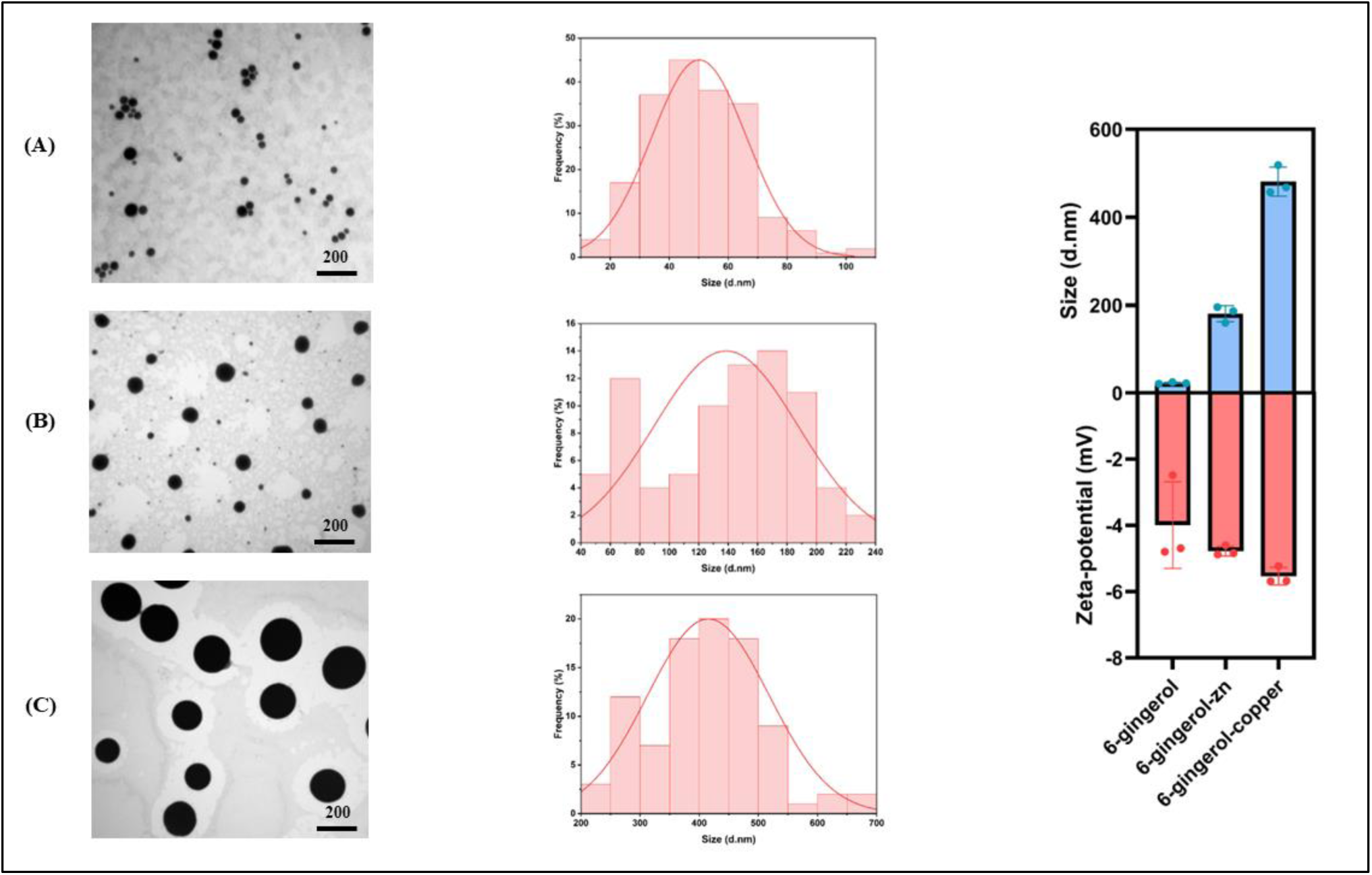
Morphological and physicochemical characterization of 6-gingerol SEDDS formulations. Representative TEM images and corresponding TEM-derived particle size distributions of **(A)** 6-gingerol SEDDS, **(B)** 6-gingerol-Zn SEDDS, and **(C)** 6-gingerol-Cu SEDDS. Scale bars = 200 nm. Particle size distribution histograms are presented in the middle panels. The right panel shows the mean hydrodynamic droplet diameters and Zeta potentials determined by DLS. Data are presented as mean ± SD from triplicate measurements.

DLS measurements further showed differences in the hydrodynamic diameters of the three formulations (Figure 5 and Table 1). The mean droplet size was 23.15 ± 1.73 nm for 6-gingerol SEDDS, 180.93 ± 18.21 nm for 6-gingerol-Zn SEDDS, and 481.23 ± 32.16 nm for 6-gingerol-Cu SEDDS. The mean particle size showed a gradual increase in the order of 6-gingerol SEDDS, 6-gingerol-Zn SEDDS, and 6-gingerol-Cu SEDDS. The particle size distributions observed by TEM showed a similar overall trend, although there were some differences between the particle sizes obtained by TEM and DLS.

**Table 1.** Physicochemical Characterization of the Prepared SEDDS Formulations.

| Formulation | Size (nm) | PDI | Zeta potential (mV) |
|---|---|---|---|
| 6-Gingerol SEDDS | 23.15 ± 1.73 | 0.232 ± 0.013 | -3.99 ± 1.31 |
| [6-Gingerol-Zn] SEDDS | 180.93 ± 18.21 | 0.241 ± 0.048 | -4.77 ± 0.15 |
| [6-Gingerol-Cu] SEDDS | 481.23 ± 32.16 | 0.152 ± 0.142 | -5.53 ± 0.26 |

The PDI values of the three formulations were 0.232 ± 0.013, 0.241 ± 0.048, and 0.152 ± 0.142, respectively (Table 1). The average PDI of all formulations was less than 0.25 and the formulation with copper presented greater variability in the PDI measurements. The surface potentials of 6-gingerol, 6-gingerol-Zn and 6-gingerol-Cu SEDDS were −3.99 ± 1.31, −4.77 ± 0.15 and −5.53 ± 0.26 mV, respectively. All showed a relatively low negative potential. In general, the results of TEM and DLS indicate that 6-gingerol SEDDS with different metal-associated forms have different droplet size and dispersion characteristics.

TEM and DLS analyses demonstrated the formation of dispersed systems with distinct particle size characteristics depending on the formulation composition. The incorporation of the Cu- and Zn-associated preparations was accompanied by differences in mean droplet size, while all three formulations exhibited slightly negative zeta potentials. These results provide an initial physicochemical characterization of the prepared SEDDS formulations; however, their long-term physical stability and behavior under different dispersion conditions were not evaluated in the present study.

### 3.4. Cytocompatibility of 6-Gingerol Formulations and Metal-Associated Systems

The metabolic activity of neutrophils was determined by the MTT assay to assess the effects of the 6-gingerol and metal-associated formulations. The cytocompatibility of the SEDDS vehicle was first assessed to determine the concentration range suitable for subsequent experiments (Figure 6A). When the vehicle concentration was not higher than 0.025% (v/v), the cellular MTT signal was similar to that of the untreated control group. In comparison, higher vehicle concentrations (0.05-0.2%, v/v) were accompanied by decreased MTT signals and increased data variability, indicating that the effect of the SEDDS vehicle on cellular metabolic activity was related to its concentration.

**Figure 6.**
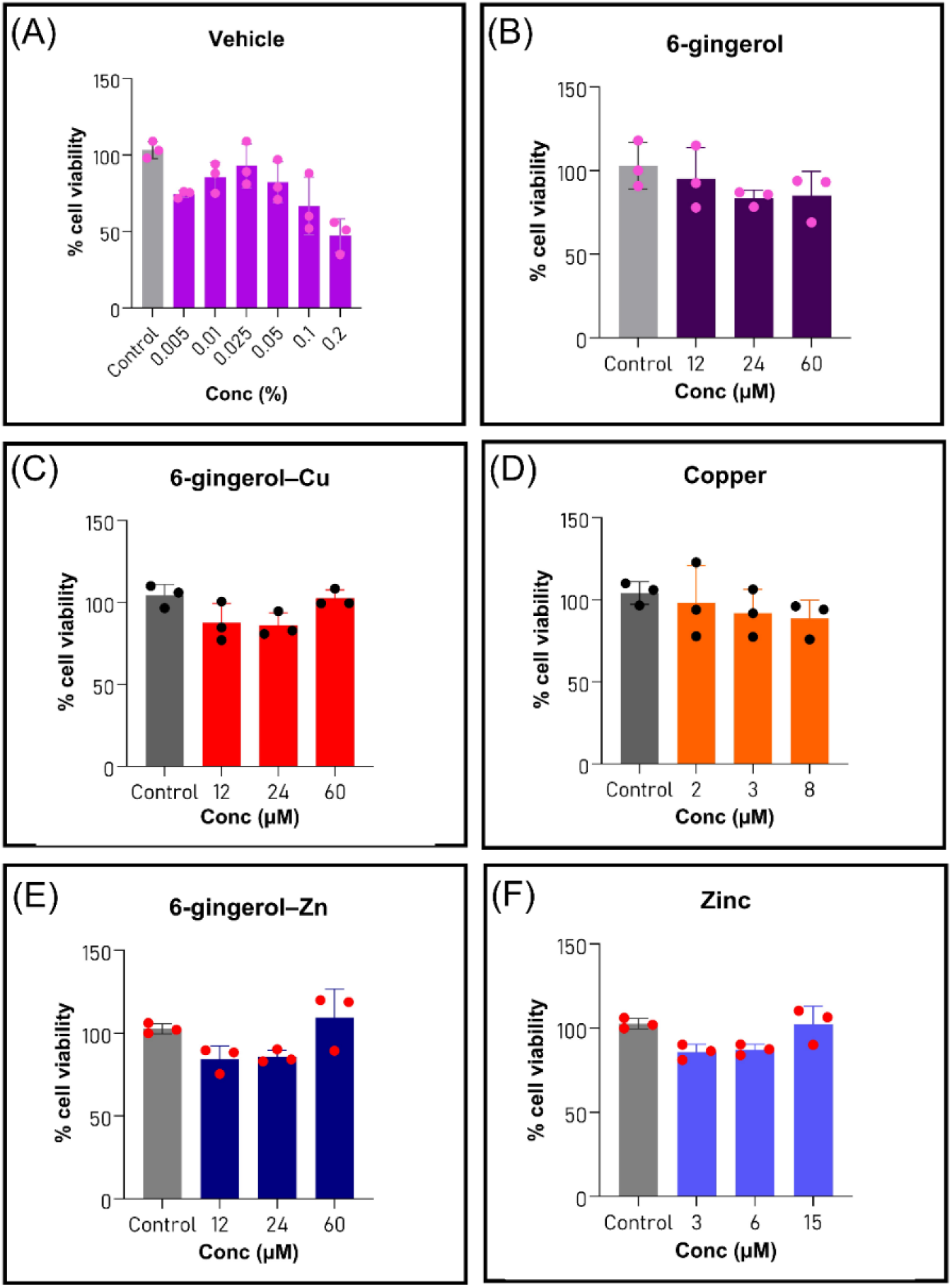
Effects of 6-gingerol formulations and metal-associated preparations on neutrophil metabolic activity. MTT assay responses of mouse bone marrow-derived neutrophils following exposure to **(A)** SEDDS vehicle, **(B)** 6-gingerol SEDDS, **(C)** 6-gingerol-Cu SEDDS, **(D)** Cu(NO3)2·3H2O, **(E)** 6-gingerol-Zn SEDDS, and **(F)** ZnCl2. Data are presented as mean ± SD (n = 3).

Subsequently, the effects of 6-gingerol and its metal-associated formulations were examined at approximately 12, 24, and 60 µM (Figure 6B, C, and E). The MTT signal in the 6-gingerol SEDDS treatment group showed a certain decrease with increasing concentration; the response at 12 µM was close to that of the untreated control, while it was slightly lower at 24 and 60 µM (Figure 6B). In comparison, the MTT signal of the 6-gingerol-Cu formulation was close to the control level at all tested concentrations, and the response at 60 µM was slightly higher than that at the lower concentrations (Figure 6C). Likewise, 6-gingerol-Zn formulation demonstrated a relatively stable MTT signal in the range of tested concentrations, with a slight increase at the highest concentration (Figure 6E).

We also analyzed the MTT responses after treatment with Cu(NO3)2·3H2O and ZnCl2 to assess the effects of the individual metal components on neutrophils (Figure 6D and F). An intermediate concentration of copper salt induced a moderate decrease of the MTT signal, while the lowest concentration of copper salt showed a response similar to the untreated control (Figure 6D). ZnCl2 also showed a decrease in MTT signal at lower test concentrations, while the response at the highest concentration was close to or slightly higher than the control level (Figure 6F). No metal salt showed a consistent concentration dependent decrease over the range tested.

The results of the MTT overall show differences in the effects of the SEDDS vehicle, 6-gingerol, metal-associated formulations and individual metal salts on neutrophil metabolic activity. The MTT signals of the copper- and zinc-associated formulations were relatively close to those of the untreated control under the tested conditions, and the 6-gingerol SEDDS and some metal salt treatment groups showed a certain degree of signal reduction.

### 3.5. Effects of 6-Gingerol Formulations on NET-Associated Morphology and MPO Activity

The effect of 6-gingerol and its metal-associated SEDDSs on neutrophil responses was assessed by immunofluorescence microscopy and MPO activity upon stimulation with PMA. The morphological changes associated with NETs were observed using DAPI to label DNA and an anti-MPO antibody to visualize MPO distribution (Figure 7). The neutrophils in the vehicle control group exhibited mostly compact nuclear morphology with few extracellular DNA-associated structures. After PMA stimulation, we observed elongated and diffuse DNA-positive structures, as well as MPO immunofluorescence signals, which showed morphological features associated with NET formation. Compared with the PMA group, extracellular DNA- and MPO-associated staining structures were less evident in the representative images of the groups treated with 6-gingerol and its metal-associated formulations. Among them, the 6-gingerol-Cu treatment group showed less extracellular DNA-associated staining, and cells with compact nuclear morphology were observed. The 6-gingerol-Zn treatment group also showed extracellular DNA and MPO staining features different from those of the PMA group. These observations suggest differences in NET-associated morphological features of neutrophils after treatment with different formulations.

**Figure 7.**
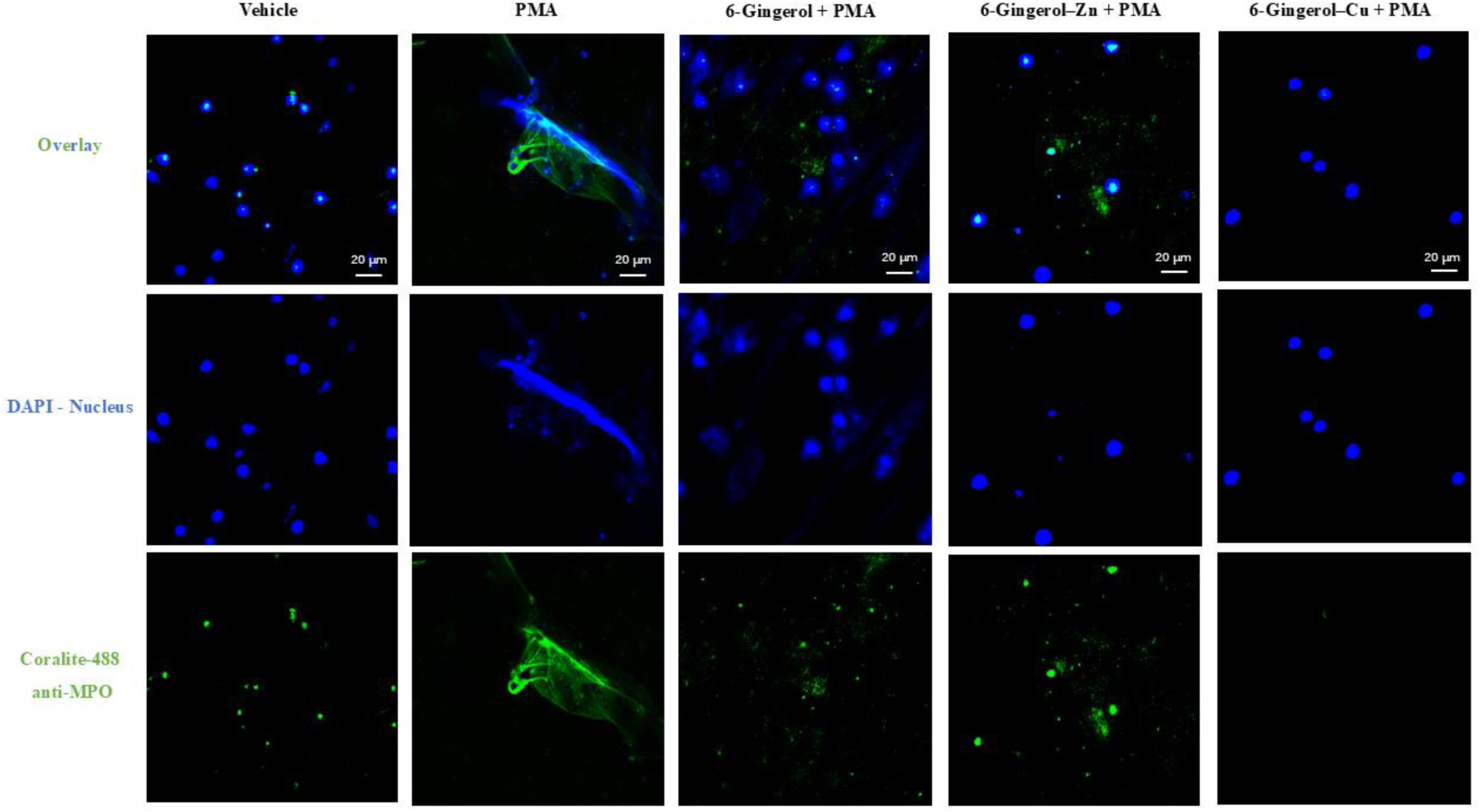
Immunofluorescence imaging of NET-associated morphological features in PMA-stimulated neutrophils treated with 6-gingerol formulations. Representative confocal fluorescence images of mouse bone marrow-derived neutrophils under vehicle control, PMA stimulation, and PMA stimulation combined with 6-gingerol, 6-gingerol-Zn, or 6-gingerol-Cu SEDDS treatment. Scale bars = 20 µm.

The MPO activity in the culture supernatant of neutrophils after PMA stimulation was further measured (Figure 8). Compared with 0.339 U/mL in the vehicle control group, PMA stimulation increased MPO activity to 0.598 U/mL. After 6-gingerol SEDDS treatment, MPO activity decreased to 0.375 U/mL, about 37.4% lower than that in the PMA group. The MPO activity after 6-gingerol-Zn treatment was 0.355 U/mL, about 40.7% lower. The 6-gingerol-Cu treatment group had the lowest MPO activity, 0.276 U/mL, about 53.9% lower than that in the PMA group. Among the three tested formulations, the copper-associated formulation showed the lowest measured MPO activity.

**Figure 8.**
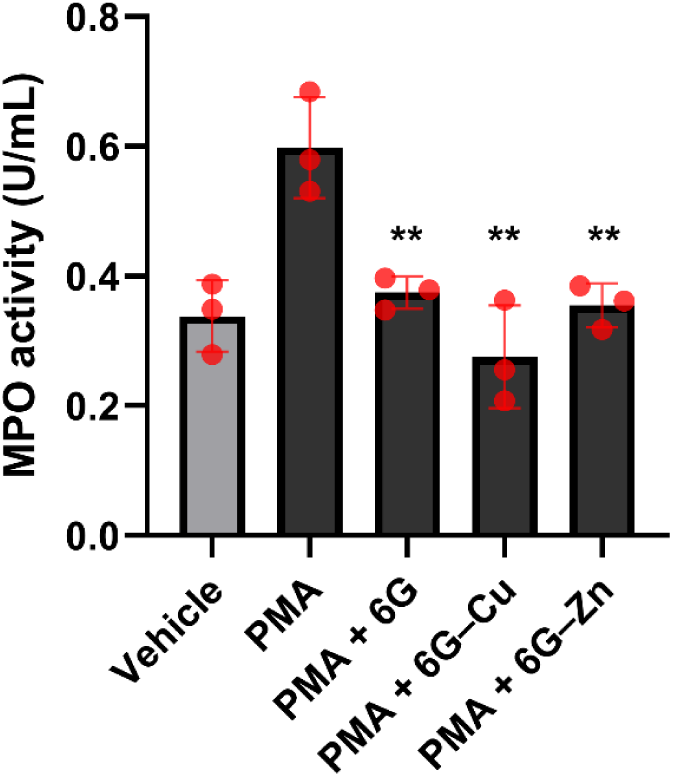
Effects of 6-gingerol and its metal-associated SEDDS formulations on MPO activity in PMA-stimulated neutrophils. MPO activity was measured in culture supernatants of mouse bone marrow-derived neutrophils following treatment with vehicle, PMA alone, or PMA combined with 6-gingerol, 6-gingerol-Cu, or 6-gingerol-Zn SEDDS formulations. MPO activity is expressed in U/mL. Data are presented as mean ± SD (n = 3). Statistical analysis was performed using one-way ANOVA followed by Dunnett’s multiple comparisons test. **p < 0.01 vs the PMA-treated group.

Combining the immunofluorescence and MPO activity results, after treatment with different 6-gingerol formulations, PMA-stimulated neutrophils showed different changes in extracellular DNA-associated morphology and MPO activity. Among them, the copper-associated formulation was accompanied by lower MPO activity and less evident extracellular DNA-associated staining. MPO activity reflects the enzyme activity changes under the assay conditions and NETs related morphological observations provide the corresponding qualitative cytological information, together they describe the characteristics of neutrophil response after treatment with different formulations.

## 4. Discussion

This study investigated the interactions of 6-gingerol with copper and zinc ions and evaluated the physicochemical properties of the corresponding SEDDS formulations and their effects on neutrophil responses in vitro. The results indicated that the addition of metal ions was accompanied by changes in spectral characteristics, molecular aggregation behavior and SEDDS droplet size of 6-gingerol. In contrast, the three different 6-gingerol preparations reduced MPO activity in the culture supernatant of PMA-activated neutrophils with the copper-associated formulation showing the lowest measured value.

6-Gingerol contains several oxygen-containing functional groups, which provide possible sites to interact with metal ions. Formation of associated systems between gingerol and metal ions and their related biological properties have been reported in previous studies. UV-Vis and FTIR analyses of the present study revealed that the addition of Cu^2+^ and Zn^2+^ changed the absorption properties of 6-gingerol and the vibrational surroundings of some functional groups, which was a support for the existence of metal-6-gingerol interactions. MD simulations further showed that molecular aggregation occurred in both metal systems, accompanied by changes in Rg and SASA. Interaction energy analysis suggested that electrostatic interactions made an important contribution to the molecular organization behavior in the simulated systems. Spectral analysis and molecular dynamics simulations provided information on metal-6-gingerol interactions from the perspectives of experimental observation and computational modeling, respectively.

Physicochemical characterization of the SEDDS showed that the mean droplet sizes of the 6-gingerol, zinc-associated, and copper-associated formulations were 23.15, 180.93, and 481.23 nm, respectively, and TEM observations showed a similar overall trend. These particle size differences may be related to the physicochemical characteristics of the added samples and their distribution in the oil and surfactant systems. All three formulations showed relatively low negative zeta potentials, consistent with the characteristics of dispersion systems using nonionic surfactants. Notably, the copper-associated formulation had the largest mean droplet size but the lowest measured MPO activity, indicating that these two indicators showed different trends among the formulations compared in this study.

Previous studies have shown that 6-gingerol can regulate neutrophil activation and NET formation and exhibits certain biological activity in lupus-related experimental models. On this basis, this study compared the effects of 6-gingerol and its metal-associated SEDDS formulations on neutrophil responses after PMA stimulation. MTT results showed that the copper- and zinc-associated formulations maintained relatively stable cellular metabolic responses within the tested concentration range. Immunofluorescence observations showed that, compared with the PMA-stimulated group, extracellular DNA- and MPO-associated structures in representative images of the formulation-treated groups were less evident. Simultaneously, the 6-gingerol, zinc-associated, and copper-associated SEDDS formulations reduced MPO activity in the culture supernatant by about 37.4%, 40.7%, and 53.9%, respectively, with the copper-associated formulation showing the lowest measured value. MPO activity can reflect alterations in neutrophil granule enzyme release and catalytic state and is associated with NET-related structures. Therefore, the changes in MPO activity and the NET-associated morphological features observed in this study should be recognized as two interrelated but distinct biological indicators. These results illustrate the differences of cellular responses to different metal-linked 6-gingerol compositions under PMA stimulation, which provide experimental basis for the further investigation of their biological effects.

## 5. Conclusion

In this study, SEDDS formulations containing 6-gingerol and its copper- and zinc-associated forms were prepared, and their physicochemical properties and in vitro biological performance were evaluated. UV-Vis, FTIR, and molecular dynamics simulations showed that the introduction of metal ions was accompanied by changes in the molecular interactions and aggregation behavior of 6-gingerol. DLS and TEM analyses showed that different formulations had clearly different droplet size characteristics. In PMA-stimulated mouse bone marrow-derived neutrophils, all three formulations reduced MPO activity in the culture supernatant and showed different NET-associated morphological features, with the copper-associated formulation having the lowest MPO activity. The present study shows a difference in the physicochemical properties and in vitro neutrophil response of the metal-associated 6-gingerol SEDDS, providing preliminary experimental evidence for further investigation of the biological effects and pharmaceutical properties of such formulations.

## Acknowledgments

We thank all current and former members of the Laboratory for their technical assistance a special thanks to Sun Jiang for training in bone marrow neutrophil isolation, Zhang Yuelin for initial guidance on laboratory equipment and procedures, and Tshepo Nkwane for technical help and his assistance in obtaining and forwarding the animal experiment quality certificate.

## Authors’ contributions

DH: Conceptualization, Methodology, Investigation, Data curation, Formal analysis, and Writing -original draft; LJ: Supervision and Writing -review & editing; FL: Supervision.

## References

[1] Shahzad A, Ni Y, Yang Y, Liu W, Teng Z, Bai H, Liu X, Sun Y, Xia J, Cui K, Duan Q, Xu Z, Zhang J, Yang Z, Zhang Q. Neutrophil Extracellular Traps (NETs) in health and disease. Mol Biomed. 2025 Dec 3;6(1):130. doi: 10.1186/s43556-025-00337-9.

[2] Ballester P, Cerdá B, Arcusa R, Marhuenda J, Yamedjeu K, Zafrilla P. Effect of Ginger on Inflammatory Diseases. Molecules. 2022 Oct 25;27(21):7223. doi: 10.3390/molecules27217223.

[3] Ali RA, Gandhi AA, Dai L, Weiner J, Estes SK, Yalavarthi S, Gockman K, Sun D, Knight JS. Antineutrophil properties of natural gingerols in models of lupus. JCI Insight. 2021 Feb 8;6(3):e138385. doi: 10.1172/jci.insight.138385.

[4] Magnano GC, Glerean M, Dall’Acqua S, Abrami M, Larese Filon F, Carton F, et al. Enhanced transdermal delivery of [6]-gingerol via co-administration of Acmella oleracea and Zingiber officinale lipophilic extracts. Int J Pharm. 2026;695:126745. doi:10.1016/j.ijpharm.2026.126745.

[5] Zick SM, Djuric Z, Ruffin MT, Litzinger AJ, Normolle DP, Alrawi S, et al. Pharmacokinetics of 6-gingerol, 8-gingerol, 10-gingerol, and 6-shogaol and conjugate metabolites in healthy human subjects. Cancer Epidemiol Biomarkers Prev. 2008;17(8):1930–1936. doi:10.1158/1055-9965.EPI-07-2934.

[6] Khdary NH, Alangari AA, Katubi KM, Alanazi M, Alhassan A, Alzahrani SD, et al. Synthesis of gingerol-metals complex and in-vitro cytotoxic activity on human colon cancer cell line. Cancer Manag Res. 2023;15:87–98. doi:10.2147/CMAR.S391546.

[7] Chuljerm H, Paradee N, Katekaew D, Nantachai P, Settakorn K, Srichairatanakool S, et al. Iron chelation property, antioxidant activity, and hepatoprotective effect of 6-gingerol-rich ginger (Zingiber officinale) extract in iron-loaded Huh7 cells. Plants (Basel). 2023;12(16):2936. doi:10.3390/plants12162936.

[8] Haase H, Rink L. Zinc signals and immune function. Biofactors. 2014;40(1):27-40. doi:10.1002/biof.1114.

[9] Fu Y, Hou L, Han K, Zhao C, Hu H, Yin S. The physiological role of copper: Dietary sources, metabolic regulation, and safety concerns. Clin Nutr. 2025;48:161–179. doi:10.1016/j.clnu.2025.03.023.

[10] Cichon I, Ortmann W, Bednarz A, Lenartowicz M, Kolaczkowska E. Reduced neutrophil extracellular trap (NET) formation during systemic inflammation in mice with Menkes disease and Wilson disease: Copper requirement for NET release. Front Immunol. 2019;10:3021. doi:10.3389/fimmu.2019.03021.

[11] Wei Q, Yang Q, Wang Q, Sun C, Zhu Y, Niu Y, et al. Formulation, characterization, and pharmacokinetic studies of 6-gingerol-loaded nanostructured lipid carriers. AAPS PharmSciTech. 2018;19(8):3661–3669. doi:10.1208/s12249-018-1165-2.

[12] Ghazwani M, Alqarni MH, Hani U, Alam A. QbD-optimized, phospholipid-based elastic nanovesicles for the effective delivery of 6-gingerol: A promising topical option for pain-related disorders. Int J Mol Sci. 2023;24(12):9983. doi:10.3390/ijms24129983.

[13] Xu Y, Wang Q, Feng Y, Firempong CK, Zhu Y, Omari-Siaw E, et al. Enhanced oral bioavailability of [6]-gingerol-SMEDDS: Preparation, in vitro and in vivo evaluation. J Funct Foods. 2016;27:703–710. doi:10.1016/j.jff.2016.10.007.

[14] Wang Q, Wei Q, Yang Q, Cao X, Li Q, Shi F, Tong SS, Feng C, Yu Q, Yu J, Xu X. A novel formulation of [6]-gingerol: Proliposomes with enhanced oral bioavailability and antitumor effect. Int J Pharm. 2018 Jan 15;535(1-2):308–315. doi: 10.1016/j.ijpharm.2017.11.006.

